# Estimation of Eastern Migratory Cape Churchill caribou reproductive success using a minimally invasive camera trap method in Wapusk National Park

**DOI:** 10.64898/2026.12.15.774385

**Authors:** Kimberly A. Lebel, Julie Colpitts, Russell R. Turner, Douglas Clark, Kaitlyn E. Harris, Matthew Van Egmond, Phoenix Combe, Ryan K. Brook

## Abstract

Migratory caribou (*Rangifer tarandus (L., 1758)*) populations across Canada are experiencing alarming declines. Accurate estimates of calf birth rates and recruitment success are critical for developing effective conservation strategies. This study aimed to evaluate the reproductive success of the Eastern Migratory Cape Churchill caribou population in Wapusk National Park, Manitoba, Canada by estimating the weekly change and standard error in calf: adult ratios from the calving to weaning periods (May 15-Aug 20) for two consecutive years (2022-2023) using an innocuous camera trap method. Calf: adult ratios were then modeled to estimate probable calf: cow ratios to facilitate comparison with other studies utilizing the standard metric of calves per 100 cows. We predicted that calf observations would peak at the end of the parturition period in June, with a steady decrease during the pre-weaning period (Jul – Aug), as this is when calves are most vulnerable to environmental changes and predation. Estimated calves per 100 cows, averaged across both years, peaked during Jul 24 – Jul 30 (median=42.1; 95% CI [36.4, 50.2])) before decreasing thereafter. A multi-year study monitoring changes in reproductive rates and recruitment across a broader geographical zone will allow for more precise analysis of population dynamics and overall reproductive and recruitment success.

**Plain Language Summary:** Using Trail Cameras to Estimate How Many Caribou are Born Each Year in Wapusk National Park

Migratory caribou are highly mobile, living in the forest during winter and moving long distances to the Arctic tundra each summer. Caribou typically give birth to a single calf each spring. We monitored the number of calves born each year for two years using trail camera photos to examine population health. A standard method was used that estimates the number of calves per 100 cows in order to compare results with other studies. We used trail cameras to monitor caribou reproduction in the north end of Wapusk National Park, Manitoba, Canada, counting both calves and adults for three consecutive months to estimate how many calves survived to the fall.

## Introduction

Migratory caribou (*Rangifer tarandus (L., 1758)*) are an ecological and cultural keystone species due to their vital role as a wide-ranging grazing animal and prey species (Newton et al. 2015; Gagnon et al. 2023). Historically, caribou were found in large numbers and played a critical role in the cultural and food systems of many Indigenous Peoples (Festa-Bianchet et al. 2011). Caribou populations across Canada have experienced drastic declines, with the endangered Eastern Migratory caribou population decreasing by >80% in the past 35 years (Côte and Festa-Bianchet 2017). Eastern Migratory Caribou were assessed as endangered by the Committee on the Status of Endangered Wildlife in Canada (COSEWIC) in 2017, however they have not yet received legal protection from a Schedule 1 classification under the Species at Risk Act (*Species at Risk Act* 2002; Côte and Festa-Bianchet 2017). While the cause of the caribou decline remains subject to ongoing scientific investigation, it is often attributed to cumulative effects of habitat loss and disruption due to human activity and changing climate conditions, predation, and over-harvesting (Newton et al. 2015; Côte and Festa-Bianchet 2017).

The Cape Churchill caribou herd is a subpopulation of Eastern Migratory Caribou that occupies approximately of 27,192 km^2^, spanning from their boreal winter range in the southern interior of Manitoba to their tundra summer range, which lies largely within the boundaries of Wapusk National Park (Côte and Festa-Bianchet 2017; Government of Canada 2025). The herd is believed to be stable, with population estimates fluctuating between 1,000 to 3,000 over the past 25 years, although monitoring has been sporadic (Brook and Leask, unpublished data, 2018; Government of Canada 2025). Manitoba Hydro conducted an aerial survey in February 2025 to estimate winter caribou abundance in the Keeyask region where three distinct migratory caribou herds occupy periodically, including the Cape Churchill herd. The survey estimated a total sample of 326 to 780 individuals in the region, with 27 calves per 100 adults (Wildlife Resource Consulting Services MB Inc. 2025). A 2014 assessment and status report by COSEWIC states that a minimum of 28.9 calves per 100 cows must be observed in the winter months to indicate caribou herd stability (Bergerud and Elliott 1998; Couturier et al. 2018). Ultimately, more specific population and age ratio estimates of the Cape Churchill caribou herd are needed to accurately predict long-term herd stability.

Adult female caribou survival and reproductive health are arguably the most important contributors to herd stability, second only to calf survival (Harris et al. 2008; Boulanger et al. 2011; Johnson et al. 2022; Vuillaume et al. 2023). Access to quality forage during lactation is vital to promote maternal health and favourable calf survival rates (Newton et al. 2015). Environmental changes driven by anthropogenic climate change and habitat disturbance suggest that calf survival may be impacted by maternal ability to adapt generational migration routes and habitat selection from calving in the spring to weaning in the fall (Vuillaume et al. 2023). Further, while population composition research is important for understanding the factors influencing adult female and calf survival, minimally invasive research methods are optimal to avoid exacerbating disruption during the critical calving and post-calving periods and to promote the conservation of the populations being studied (Jewell 2013; Newton et al. 2015; Vuillaume et al. 2023).

Quantifying age ratios for caribou has traditionally relied on techniques such as satellite collars and aerial surveys, yet both can be limited by cost, labour requirements, and notable safety risks for both operators and wildlife (Sasse 2003; Trolliet et al. 2014; Baldwin et al. 2023). The use of trail cameras to estimate population ratios is a promising direction for wildlife conservation research, addressing some limitations of traditional monitoring methods (Trolliet et al. 2014; Ausband et al. 2022). For species such as caribou and other ungulates where developmental stages are visually distinguishable, camera data provide a minimally invasive means of estimating age ratios while overcoming the challenge of observing these species in remote environments during key biological stages (Trolliet et al. 2014; Vuillaume et al. 2023).

This study utilizes data obtained from a network of trail cameras (n=92) in Wapusk National Park to analyze reproductive success of the Eastern Migratory Cape Churchill caribou herd by estimating calf: adult and calf: cow ratios during the calving (May – Jun) and pre-weaning (Jul – Aug) periods. We predicted that calf observations would peak at the end of the parturition period in June, followed by a steady decrease during the pre-weaning period (Jul – Aug), as this is when calves are most vulnerable to environmental changes and predation. We expected the observed calf: adult ratios in August to exceed the minimum winter recruitment ratio of 28.9 calves per 100 cows, reflecting the apparent long-term stability of this herd. Lastly, we hypothesized that quantifying age ratios from trail camera data would be effective and align with age ratios estimated from aerial surveys of similar caribou herds.

## Materials and Methods

### Study Area

The study area was in the summer range of the Eastern Migratory Cape Churchill caribou population as determined by unpublished satellite collaring data (Brook and Leask, unpublished data, 2018). This area overlapped with Wapusk National Park and included the core calving zone located at Cape Churchill (58.68°N and 93.24°W) along the western coast of Hudson Bay in Manitoba, Canada in the Hudson Plain Ecozone. The area is mostly tundra, with only small occassional patches of white spruce (*Picea glauca*), black spruce (*Picea mariana*), and tamarack (*Larix laricina*). The landscape is dominated by extensive wet sedge fens and thin strips of upland minimally vegetated relict beach ridges, and small patches of willow (*Salix sp.*). The average annual temperature from 1961-1990 was recorded at −5.8°C and is predicted to reach an average of 0.3°C by 2051, with continued high anthropogenic emission rates (Parks Canada 2025). The total precipitation in Wapusk is expected to increase from the recent average of 522 mm annually to 606 mm annually by 2051, with estimates of about 45% precipitation as snow (Environment and Natural Resources 2026).

**Figure 1.**
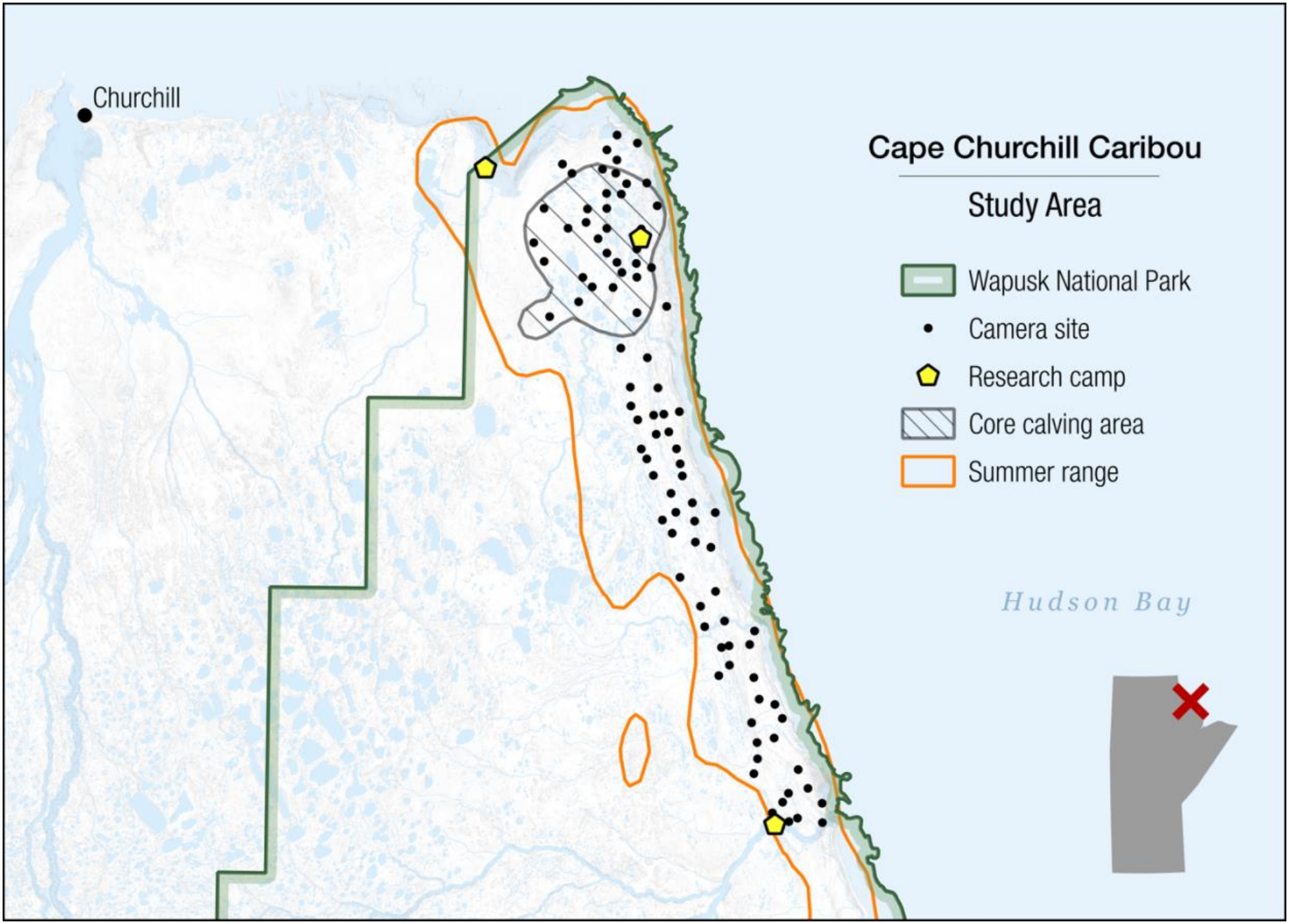
Distribution of Eastern Migratory Cape Churchill Cape Churchill Caribou summer range with n = 92 cameras based on a stratified random distribution in Wapusk National Park, Manitoba, Canada along the western Hudson Bay coast. Map created by M. Van Egmond.

### Study population

The Eastern Migratory Cape Churchill caribou population has received relatively little scientific attention, with Campbell (1994) providing one of the few comprehensive ecological studies of the herd. Historically this population has been described as forest-tundra dwelling caribou (Pond et al. 2016), barren-ground caribou (Gunn et al. 2011), coastal caribou (Abraham et al. 2012), and most recently as an Eastern Migratory ecotype (Klütsch et al. 2016; Côte and Festa-Bianchet 2017). The barren-ground Bluenose-East caribou herd in Northwest Territories has been estimated to have 50-70% breeding females in the herd, based on aerial photo surveys from 2010 to 2021 (Adamczewski et al. 2017; Boulanger et al. 2024). Similarly, the Pen Island herd, ranging along the Hudson Bay coast in Ontario and parts of northeastern Manitoba, is estimated to be composed of 50% adult females based on summer aerial surveys from 2008 (Abraham et al. 2012). Herd composition estimates for the Cape Churchill caribou herd are currently unavailable, prompting the use of demographic data from comparable caribou herds to inform assumptions regarding the proportion of adult females in this study.

Potential predators are primarily wolves (*Canis lupus* Linnaeus, 1758; Parker 1973), though other potential predators may include: polar bears (*Ursus maritimus* Phipps, 1774; Brook and Richardson 2002), grizzly bears (*Ursus arctos* Linnaeus., 1758; Clark et al. 2022), American black bears (*Ursus americanus* Pallas, 1780; Clark et al. 2018), wolverines (*Gulo gulo* Linnaeus, 1758), and golden eagles (*Aquila chrysaetos,* Linnaeus, 1758; Asselin et al. 2013).

### Trail Camera Monitoring

We deployed 92 motion-activated HP2XODG HyperFire 2 Professional Cover IR Reconyx trail cameras within the caribou summer range in September 2021. Camera distribution was based on a stratified random design using a 500m x 500m grid over the study area. Each grid was stratified into four zones with 23 cameras in each zone. Cameras were distributed equally between wet fens (n=47) and dry relict beach ridges (n=45), the two predominant habitat types in the region (Brook 2001).

Cameras were attached to 2.5 m metal T-posts and anchored 45 cm into the ground. Each camera was encased in a Reconyx Heavy Duty Security Enclosure and situated 80 cm above ground level facing due north. Each camera contained one 128 GB SD card and 12 lithium-ion batteries. Each camera was serviced once per year in August to change the batteries and SD cards, download data, and replace any damaged equipment. Each camera was programmed to capture three consecutive photos when activated by movement in front of the camera. Each camera was further programmed to take a photo every day at noon to monitor potential data bias from camera failure.

All photos were classified visually as: adult male, adult female, and calf of the year. Classification was based on morphological characteristics such as antler size and shape, presence or absence of antlers (mature females retain their antlers until immediately after parturition), penis sheath on mature males, vulva patch on females, and the size and color of calves of the year. Males and females can also be differentiated by the shape of the rump patch, with females displaying a wider, square-shaped rump patch and males displaying a heart-shaped rump patch. Post-parturient females before the weaning period will often have a calf very close to them, although calves may wander occasionally and proximity to calves alone does not guarantee a mature female sex classification. Any caribou assessed to not be a calf of the year and that could not be identified by sex with confidence were classified as ‘unknown’.

To assess classification accuracy, a verification step was conducted on a sample of 147 random images (n=147; 2022: n=98; 2023: n=49), with observers unaware of original age and sex classifications. Individual animals were classified by age and sex as follows: calves (<1 yr); adult females (>1 yr with visible female sex characteristics); adult males (>1 yr with visible male sex characteristics); and unknown adults (>1 yr with insufficient visible characteristics to classify sex with confidence).

**Figure 2.**
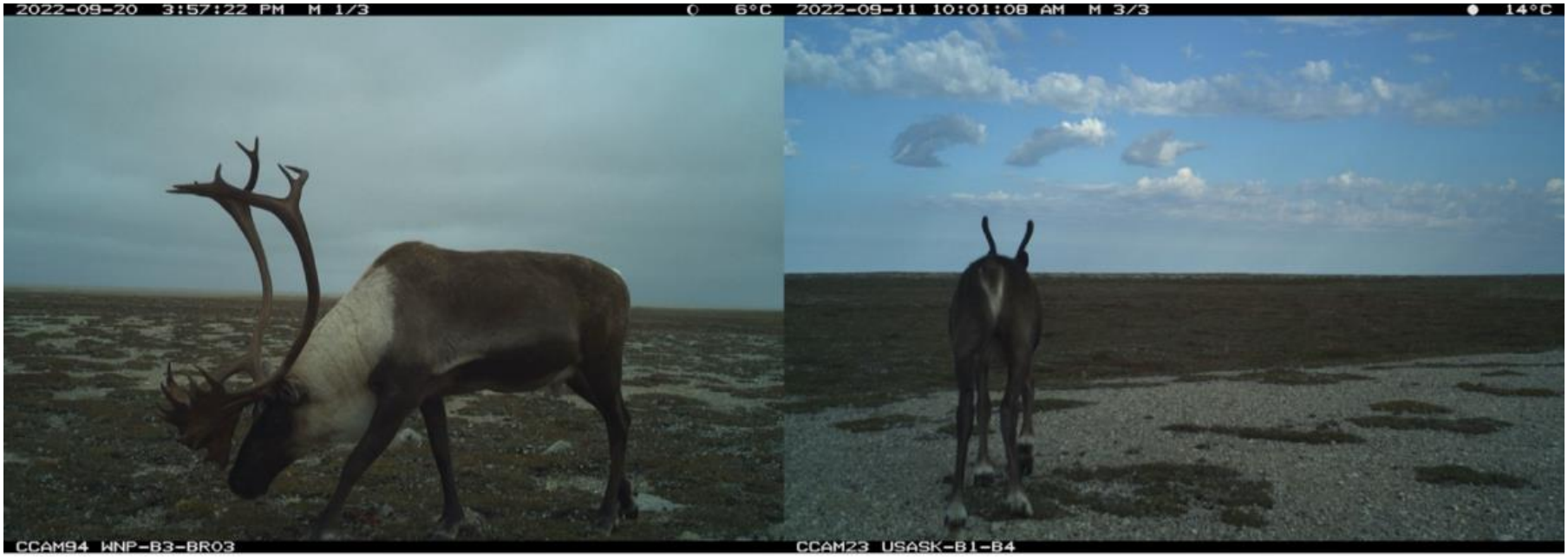
Mature male caribou in late summer with visible penis sheath for accurate sex classification (left); juvenile male caribou in late summer with visible heart-shaped rump patch morphology for accurate sex classification (right)

**Figure 3.**
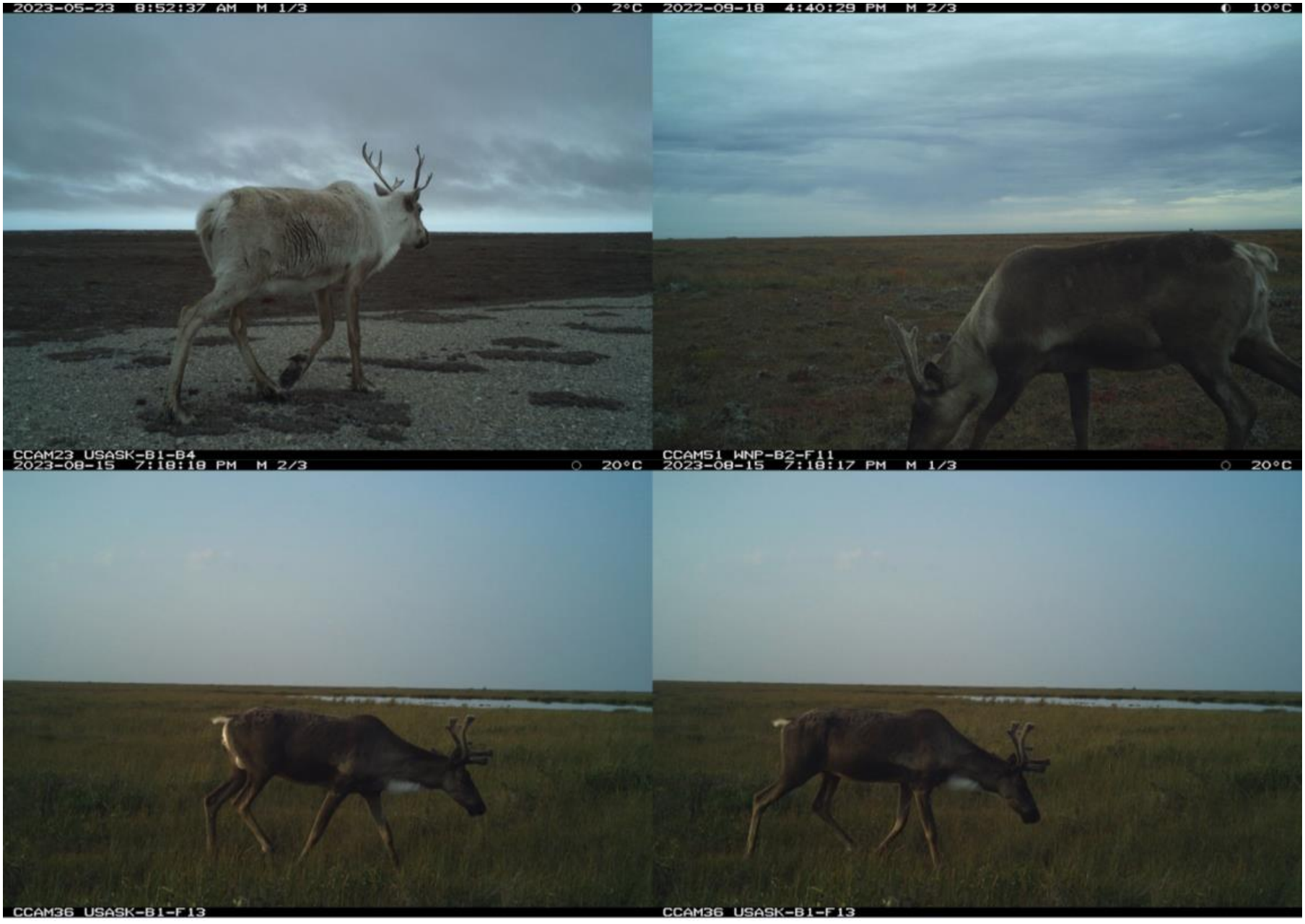
Mature female caribou in the pre-calving period of early spring with visible square-shaped rump patch formation and visible vulva patch (top left); mature female caribou in the pre-weaning period of late summer with visible square-shaped rump patch formation and visible vulva patch (top right); mature female caribou in the pre-weaning period of late summer with visible milk sac distinguished from a scrotum due to visible wide rump patch formation and lack of penis sheath in subsequent ventral images (bottom left and right)

**Figure 4.**
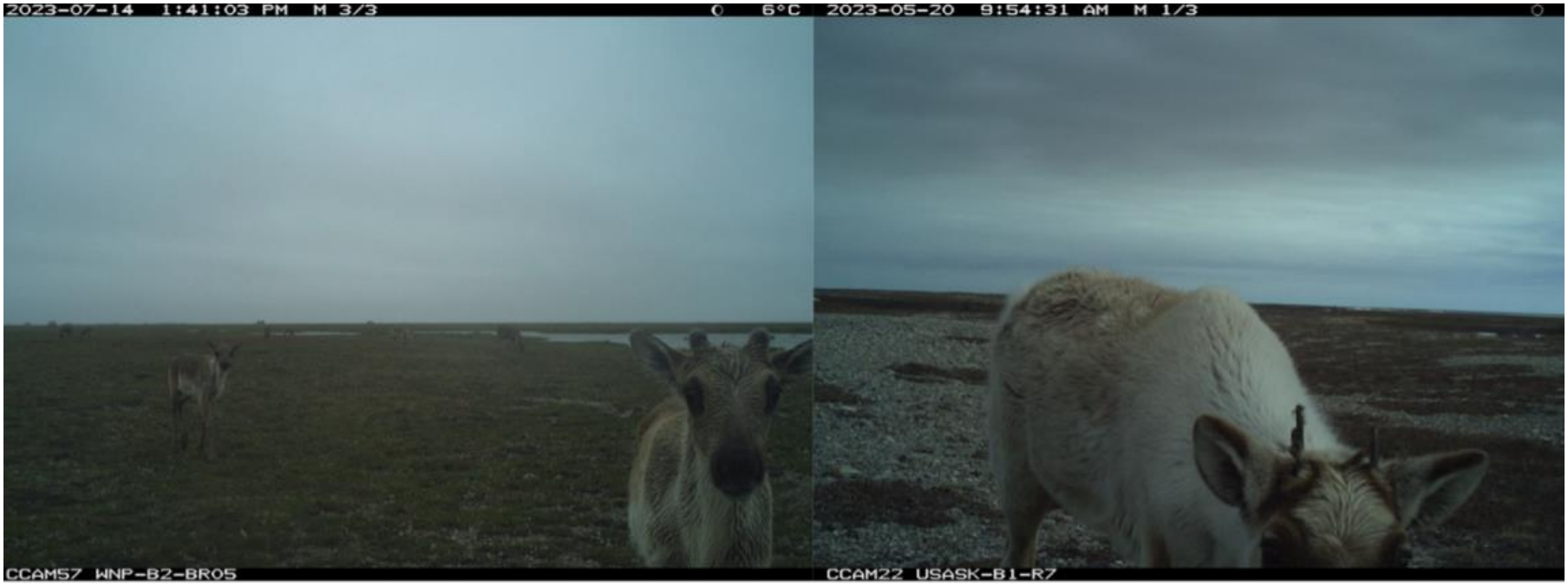
Yearling caribou characterized by early antler growth approximately 1 year after birth in early summer (left); probable 1- to 2-year-old caribou of unknown sex characterized by slightly larger build than yearlings and antlers less developed than sexually mature female would have at this time in spring

**Figure 5.**
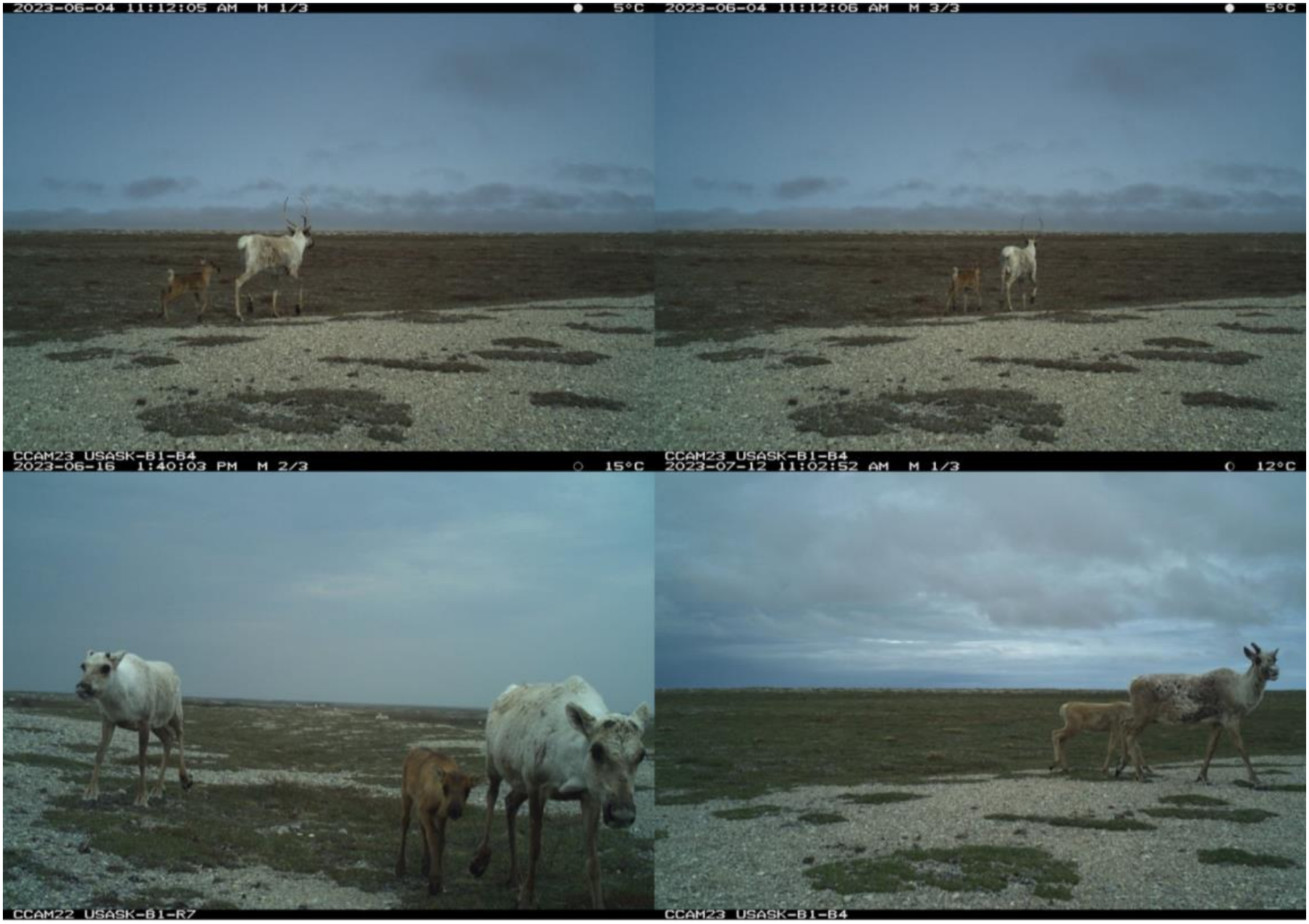
Mature adult female caribou in early summer with visible wide rump patch, milk sac, vulva patch, and small calf in close proximity shortly after calving displayed by lack of maternal antler shed (top left and right); probable mature adult female caribou in early summer with recently shed antlers and small calf in close proximity (bottom left); likely mature female caribou in mid-summer with slightly larger calf, partially shed antlers, and lack of penis sheath from ventral view (bottom right)

### Data Analysis

Since the cameras were programmed to take three consecutive photos upon the detection of movement, multiple images often capture the same individual(s). Additionally, caribou may linger in front of a camera, resulting in an overrepresentation of observations. Camera trap wildlife studies are susceptible to this type of temporal autocorrelation and may result in pseudoreplication of observations at the analysis level if not addressed (Goldstein et al. 2024). To mitigate autocorrelation in similar wildlife studies, independent detection events with specific time thresholds are often used (Burton et al. 2015). The most common detection event windows are 30 or 60 minutes, however independent events defined as ≤30 minutes may be the most advantageous when studying large groups of grazing herbivores (Peral et al. 2022). Images were therefore sorted into discrete events occurring at a single camera location within 30-minute detection windows. All statistical analyses were conducted in RStudio (v. 4.2.1, R Core Team 2025). Observations of adults and calves were aggregated into weekly totals across all 92 cameras to calculate changes in calf: adult ratios during the study period.

An event began when at least one identifiable animal appeared in the camera frame and continued for up to 30 minutes. Within each event, the maximum number of individuals observed simultaneously in each study category (e.g. adult or calf) was recorded as the total number of observations for that event. For example, an event may begin with one adult and one calf entering the field of view. As the event progressed over the next 30 minutes, an additional six adults and two calves are seen while the initial animals remain. In this case, the maximum number of animals observed simultaneously during the event would be seven adults and three calves – these values are recorded as the number of observations for that event. Calf: adult ratios were calculated for each independent event using the formula

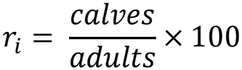

with *r_i_* representing calves per 100 adults. Weekly mean (*m*), standard deviation *(SD)*, and standard error *(SE)* of *r_i_* within each study year were calculated using the formulae,

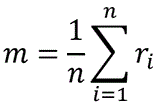

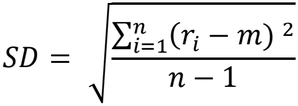

and

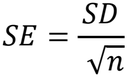

where *n* is number of independent events within that week (Table 1). A Monte Carlo sensitivity analysis was used to convert weekly calves per 100 adults to weekly calves per 100 adult females, henceforth referred to as cows, using formula

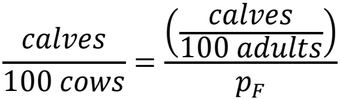

Where *p_F_* is the proportion of adult females within the herd. Because breeding female proportion could not be reliably determined for the Cape Churchill caribou herd, *p_F_* was set to range from 50-70% of the total herd, based on reported data of the barren-ground Bluenose-East and Pen Island herds. For each week, the sensitivity test sampled 20,000 possible calf: cow ratios within the programmed *p_F_* range and used those values to propose a distribution of potential calf: cow values. The median and the 2.5^th^ to 97.5^th^ percentiles were displayed as a 95% uncertainty interval (UI) to account for factor variability (Table 2). Lastly, a two-way factorial ANOVA test was conducted to determine if the variation in age ratios seen across weeks, years and the interaction between weeks and years, were statistically significant (Table 3).

**Table 1.** Eastern Migratory Cape Churchill Cape Churchill Caribou calves per 100 adults with weekly standard deviation and standard error for all weeks in study period.

| Year | Study week | n<sup>z</sup> | Mean<sup>y</sup> | SD<sup>x</sup> | SE<sup>r</sup> |
|---|---|---|---|---|---|
| 2022 | 1 | 74 | 0.54 | 4.65 | 0.54 |
| 2022 | 2 | 89 | 7.84 | 25.75 | 2.73 |
| 2022 | 3 | 96 | 19.12 | 34.93 | 3.57 |
| 2022 | 4 | 108 | 19.30 | 35.03 | 3.37 |
| 2022 | 5 | 80 | 17.81 | 31.97 | 3.57 |
| 2022 | 6 | 73 | 17.72 | 29.18 | 3.42 |
| 2022 | 7 | 41 | 22.30 | 40.98 | 6.40 |
| 2022 | 8 | 22 | 12.50 | 30.62 | 6.53 |
| 2022 | 10 | 46 | 11.64 | 24.33 | 3.59 |
| 2022 | 11 | 120 | 19.97 | 35.24 | 3.22 |
| 2022 | 12 | 122 | 14.17 | 29.94 | 2.71 |
| 2022 | 13 | 253 | 11.42 | 31.82 | 2.00 |
| 2022 | 14 | 199 | 9.44 | 28.37 | 2.01 |
| 2023 | 1 | 92 | 1.63 | 11.60 | 1.21 |
| 2023 | 2 | 100 | 6.63 | 24.07 | 2.41 |
| 2023 | 3 | 87 | 27.33 | 48.42 | 5.19 |
| 2023 | 4 | 95 | 21.27 | 39.20 | 4.02 |
| 2023 | 5 | 71 | 15.93 | 29.14 | 3.46 |
| 2023 | 6 | 37 | 24.67 | 32.56 | 5.35 |
| 2023 | 7 | 21 | 14.12 | 24.07 | 5.25 |
| 2023 | 8 | 66 | 18.01 | 29.33 | 3.61 |
| 2023 | 9 | 117 | 23.45 | 34.78 | 3.22 |
| 2023 | 10 | 69 | 30.85 | 43.56 | 5.24 |
| 2023 | 11 | 84 | 32.96 | 49.53 | 5.40 |
| 2023 | 12 | 42 | 14.29 | 35.42 | 5.46 |
| 2023 | 13 | 90 | 16.66 | 35.16 | 3.71 |
| 2023 | 14 | 51 | 18.63 | 43.54 | 6.10 |

<sup>z</sup>Number of events in study week
<sup>y</sup>Mean calves per 100 adults
<sup>x</sup>Standard deviation of calves per 100 adults
<sup>r</sup>Standard error of calves per 100 adults

**Table 2.** Eastern Migratory Cape Churchill Cape Churchill Caribou calf: cow ratio estimated using Monte Carlo sensitivity test averaged across both study years (2022; 2023)

| Study week | Median<sup>z</sup> | Low 95<sup>y</sup> | High 95<sup>x</sup> |
|---|---|---|---|
| 1 | 1.91 | 1.65 | 2.27 |
| 2 | 11.99 | 10.36 | 14.26 |
| 3 | 38.44 | 33.10 | 45.58 |
| 4 | 33.74 | 29.10 | 40.05 |
| 5 | 28.19 | 24.34 | 33.49 |
| 6 | 33.51 | 28.86 | 39.70 |
| 7 | 32.53 | 28.09 | 38.69 |
| 8 | 27.68 | 23.92 | 32.90 |
| 9 | 38.10 | 32.88 | 45.25 |
| 10 | 38.59 | 33.33 | 45.87 |
| 11 | 42.06 | 36.43 | 50.15 |
| 12 | 23.73 | 20.42 | 28.13 |
| 13 | 21.33 | 18.40 | 25.33 |
| 14 | 18.91 | 16.27 | 22.40 |

<sup>z</sup>Median value of 95% of a set string of 20,000 possible calf: cow ratios within a range of 50-70% adult females in herd
<sup>y</sup>Lower bound of 95% confidence interval
<sup>x</sup>Upper bound of 95% confidence interval

**Table 3.** Two-way factorial ANOVA testing the effects of study week, year and their interaction on event-level calf: adult ratios of Eastern Migratory Cape Churchill caribou.

| Effect | Df<sup>z</sup> | Sum sq<sup>y</sup> | Mean sq<sup>x</sup> | F-value<sup>r</sup> | p-value<sup>q</sup> |
|---|---|---|---|---|---|
| Year | 1 | 17105 | 17105 | 15.6 | 8.05 × 10<sup>-5</sup> |
| Week | 13 | 101032 | 7772 | 7.09 | 1.08 × 10<sup>-13</sup> |
| Year × Week | 13 | 18854 | 1450 | 1.32 | 0.191 |
| Residuals | 2320 | 2543420 | 1096 |  |  |

<sup>z</sup>Degrees of freedom
<sup>y</sup>Sum of squares depicting variation of each factor
<sup>x</sup>Mean square representing average variation per degree of freedom
<sup>r</sup>F-statistic depicting a ratio of explained variance to unexplained variance
<sup>q</sup>Probability value depicting probability of obtaining F-value due to chance

## Results

In the first study year (2022), weekly calf: adult ratios increased steadily from Week 1 to 3 (May 15 – Jun 4) then stayed relatively consistent during the parturition period from Week 3 to 5 (May 29 – Jun 18), ranging from 17.81 ± 3.57 (Week 5; n=80) to 19.30 ± 3.37 (Week 4; n=108).

Weekly calf: adult ratios peaked for Week 7 (22.30 ± 6.40; n = 41) from Jun 26 – Jul 2, followed by an overall decline thereafter (Figure 6). Week 9 (Jul 10 – Jul 16) had a very low sample size (n = 3); therefore, it was not included in calculation of standard error, and this point on the graph should be interpreted with caution (Figure 6; Table 1). Excluding Week 9, event sample size ranged from n=22 (Week 8; Jul 3 – Jul 9) to n=253 (Week 13; Aug 7 – Aug 13).

**Figure 6.**
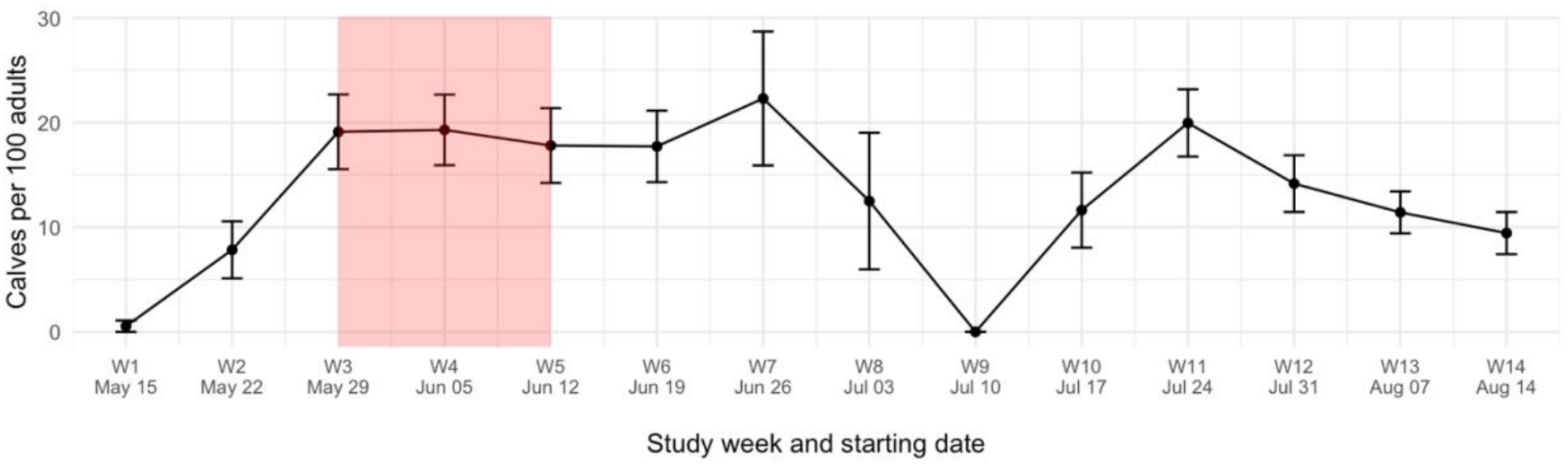
Graph of Study Year 1 (2022) displaying weekly ratios of calves per 100 adults with standard error during the study period from pre-calving in early spring to pre-weaning in late summer (May 15 – Aug 20); red bar highlights estimated parturition period from Week 3 – 5 (May 29 – Jun 18); W denotes sampling week

In the second study year (2023), weekly calf: adult ratios increased from the onset of the study period during Week 1 (May 15 – May 21) to the beginning of the parturition period in Week 3 (May 29 – Jun 4; Figure 7). There was a greater range in calf: adult ratios during the parturition period from Week 3 to Week 5 (May 29 – Jun 18) than in the previous study year, with a maximum value of 27.33 ± 5.19 (n=87) in Week 3 and a minimum value of 15.93 ± 3.46 (n=71) in Week 5 (Figure 7). Weekly calf: adult ratios in 2023 were highest during Week 10 at 30.85 ± 5.24 (n = 69) and Week 11 at 32.96 ± 5.40 (n = 84) from Jul 17 – Jul 30. A steep decline in calf: adult ratios was observed between Weeks 11 and 12, followed by a gradual increase through Week 14 (Jul 31 – Aug 20) with a range from 14.29 ± 5.46 (Week 12; n= 42) to 18.63 ± 6.10 (Week 14; n=51). Over the entire study period in 2023, event sample size ranged from n=21 (Week 7; Jun 26 – Jul 2) to n=117 (Week 9; Jul 10 – Jul 16).

**Figure 7.**
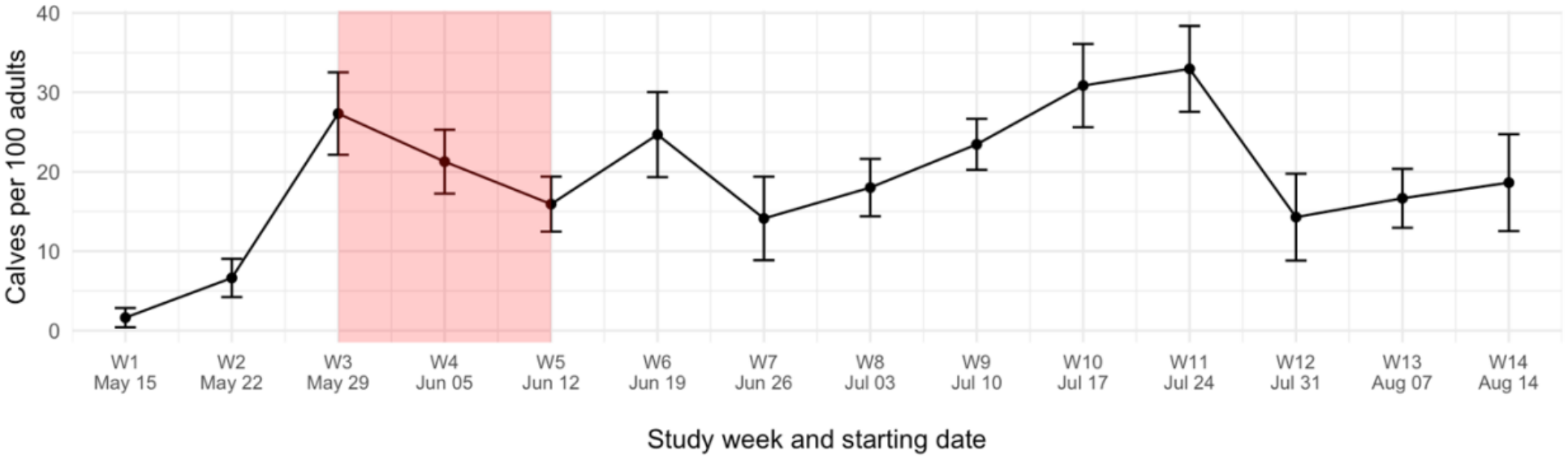
Graph of Study Year 2 (2023) displaying weekly ratios of calves per 100 adults with standard error during the study period from pre-calving in early spring to pre-weaning in late summer (May 15 – Aug 20); red bar highlights estimated parturition period from Week 3 – 5 (May 29 – Jun 18); W denotes sampling week

Averaged across both years, Week 11 (Jul 24 – 30) yielded the highest calf: adult ratio at 25.31 ± 2.95 from July 24 – 30 (Figure 8; Table 4). A two-way ANOVA test revealed that the number of calves per 100 adults differed significantly between years (F_1,2320_=15.60; p=8.05 × 10^-5^) and between weeks (F_13,2320_=7.09; p=1.08 × 10^-13^). However, the interaction between year and study week yielded no significant difference (F_13,2320_=1.32; p=0.191).

**Figure 8.**
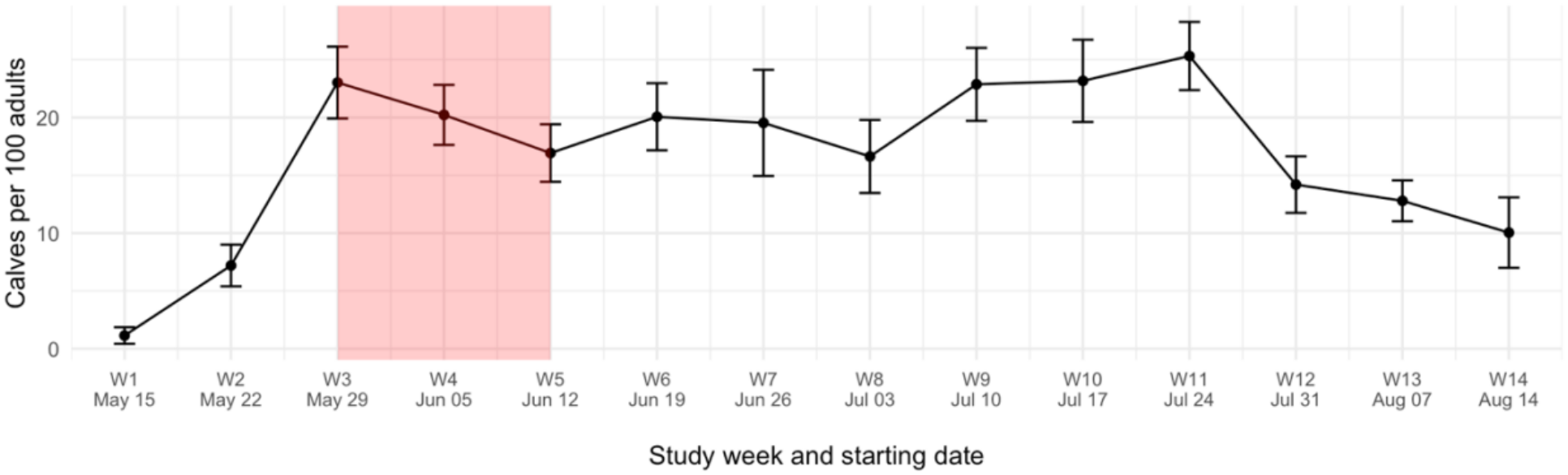
Graph of weekly ratios of calves per 100 adults averaged across both study years (2022; 2023) with standard error during the study period from pre-calving in early spring to pre-weaning in late summer (May 15 – Aug 20); red bar highlights estimated parturition period from Week 3 – 5 (May 29 – Jun 18); W denotes sampling week.

**Table 4.** Eastern Migratory Cape Churchill Cape Churchill Caribou calves per 100 adults averaged across both study years (2022; 2023)

| Study week | n<sup>z</sup> | Mean<sup>y</sup> | SD<sup>x</sup> | SE<sup>r</sup> |
|---|---|---|---|---|
| 1 | 166 | 1.14 | 9.17 | 0.71 |
| 2 | 189 | 7.20 | 24.82 | 1.81 |
| 3 | 183 | 23.02 | 41.97 | 3.10 |
| 4 | 203 | 20.22 | 36.96 | 2.59 |
| 5 | 151 | 16.92 | 30.58 | 2.49 |
| 6 | 110 | 20.06 | 30.39 | 2.90 |
| 7 | 62 | 19.53 | 36.15 | 4.59 |
| 8 | 88 | 16.63 | 29.58 | 3.15 |
| 9 | 120 | 22.87 | 34.53 | 3.15 |
| 10 | 115 | 23.17 | 38.14 | 3.56 |
| 11 | 204 | 25.31 | 42.09 | 2.95 |
| 12 | 164 | 14.20 | 31.32 | 2.45 |
| 13 | 343 | 12.79 | 32.76 | 1.77 |
| 14 | 250 | 11.31 | 32.17 | 2.03 |

<sup>z</sup>Total number of events in study week averaged across both years
<sup>y</sup>Mean calves per 100 adults averaged across both years
<sup>x</sup>Standard deviation of calves per 100 adults averaged across both years
<sup>r</sup>Standard error of calves per 100 adults averaged across both years

Assuming a proportion of 50-70% adult females, the median estimate of calf: cow ratios averaged across both years was highest during Week 11 (Jul 24 – Jul 30) at 42.1 calves per 100 cows (95% UI; Figure 9). The peak was followed by a steep decrease to 23.7 calves per 100 cows during Week 12 (Jul 31 – Aug 6) and 21.3 calves per 100 cows for Week 13 (Aug 7 – Aug 13). The median estimate of calf: cow ratios during the parturition period from Week 3 to Week 5 (May 29 – Jun 18) ranged from 28.19 (Week 5) to 38.44 (Week 3) calves per 100 cows.

**Figure 9.**
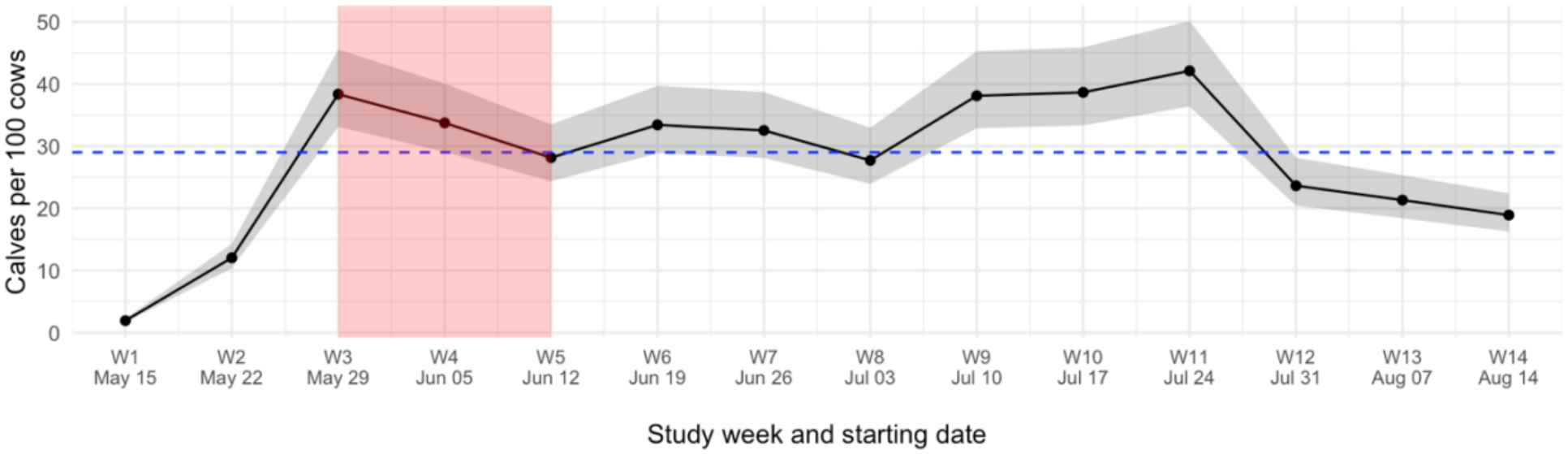
Statistically estimated weekly calves per 100 cows averaged across study years (2022; 2023) using median estimates and assumption of 50-70% mature female caribou in EMCC herd; grey ribbon displays 95% uncertainty interval within assumed proportion range; blue-dashed line displays COSEWIC minimum ratio for herd stability at y=28.9 (Couturier et al. 2018); red bar highlights estimated parturition period from Week 3 – 5 (May 29 – Jun 18); W denotes sampling week

## Discussion

The long-term survival of Eastern Migratory caribou populations depends in part on successful calf recruitment, making calf: cow ratios a useful indicator of a caribou populations’ stability (Harris et al. 2008; Johnson et al. 2022). Although these age ratios are commonly estimated through aerial surveys, trail cameras offer the potential of a less invasive approach for monitoring herd composition over extended periods of time in broad geographical zones (Trolliet et al. 2014; Baldwin et al. 2023). This study evaluated temporal changes in statistically estimated calf: cow ratios in the Eastern Migratory Cape Churchill caribou herd from parturition in May to the pre-weaning period in August across two consecutive years (2022; 2023), using a subset of trail camera data collected in Wapusk National Park. Estimated calf: cow ratios peaked during the final week of July before declining by approximately 44% the first week of August.

The ratios of caribou calves to adults were greatest during the last week of June in 2022 at 22.3 calves per 100 adults, and the last week of July in 2023 at 32.96 calves per 100 adults. These results are contrary to the hypothesis that calf: adult ratios would peak right after the parturition period in early June. While 2023 yielded higher overall ratios than 2022, seasonal patterns between the calving and pre-weaning periods did not differ significantly across both years. This suggests that the Cape Churchill caribou herd composition may have remained consistent for both years, regardless of population volume. The statistically estimated median calf: cow ratio across both study years peaked in the last week of July at 42.1 calves per 100 cows, followed by a steep decline to 23.7 calves per 100 cows the first week of August. While these data suggest a relatively rapid decline in calves over the span of one week, camera trap studies are limited by a fixed field of view; it is possible that a portion of individuals were present outside of the detection zone. Alternatively, this observed decline in calves could reflect the time period when cows and calves begin the migration outside the study zone to their winter range in the south.

Results of the two-way ANOVA test suggest that while there was a strong seasonal effect on calf: adult ratios and the number of calves per 100 adults differed notably between years, the temporal pattern of calving remained consistent across the years with differences only in magnitude rather than timing. There was a notable decrease in observed detection events during the first two weeks of July in 2022 (Week 8: n=22; Week 9: n=3) and similarly in the last two weeks of June in 2023 (Week 6: n=37; Week 7: n=21). This pattern warrants further investigation into potential drivers of this temporary mid-summer decrease in calf: adult ratios.

The consistent temporal age ratio patterns observed in the Cape Churchill caribou herd across both study years is consistent with previous findings that caribou reproductive cycles are highly synchronized regardless of changes in herd composition (Dauphine and McClure 1974). The mid-summer decrease in calf: adult ratios observed across both years could be correlated with periods of high ambient temperatures. Lochansky et al. (2025) found that the Cape Churchill caribou tend to aggregate during the warmer summer months, likely to mitigate the severity of insect harassment. The formation of large mid-summer aggregates could potentially decrease the number of caribou observations seen across multiple cameras.

The declining calf: cow ratios from 42.1 calves per 100 cows at the end of July to 23.7 calves per 100 cows only one week later, when calves are approximately 2 months old in the pre-weaning period, prompts further investigation. This value is already below the minimum of 28.9 calves per 100 cows required for herd stability, as reported by COSEWIC (Couturier et al. 2018). Further, this threshold must be met during the post-weaning period when the calf is 5 to 9 months of age from November to March, to indicate herd stability (Bergerud and Elliott 1998; Couturier et al. 2018). The observed decline in this study does not establish that the Cape Churchill herd is unstable, however it does raise questions about recruitment and highlights the potential value of monitoring age ratios over longer periods of time. Assessing weekly change in age ratios may help to identify when changes in herd composition occur, possibly informing the timing of more targeted research. The statistical estimation of calf: cow ratios from trail camera data provide a potential means of comparing age ratios across populations and with estimates obtained through aerial surveys. These estimates may also prompt further investigation into the drivers of seasonal variation in calf observations, including predation, seasonal movements, insect harassment, habitat loss, and disease. However, since this study did not directly estimate survival rates, the observed changes in age ratios cannot be attributed to calf mortality alone.

This rapid decline in estimated calf: cow ratio could indicate a period of increased calf vulnerability. Alternatively, it may reflect the time period during which calves and cows exit the study area and begin migration toward their wintering grounds south-west of Wapusk National Park. Distinguishing between true changes in herd composition and shifts in spatial distribution or detection bias remains a key limitation of this study and should be prioritized in future research. Comparing the study weeks in which a decrease in event sample size was observed across both years with the ambient temperatures recorded during those times would be a useful first step in identifying potential explanations for this consistent temporary annual mid-summer decline in caribou observations. Next, approximating when calves and cows begin to exit the study area, at what rate, and including their winter range in the study area would allow for more accurate interpretation of the rapid decline in estimated calf: cow ratios observed from the end of July to beginning of August. If a consistent departure rate could be determined, it could be used to more accurately assess changes in late-summer age ratios. Additionally, this study assigned the denominator of the calf: cow ratio as adult females >1 year of age; however, there is strong evidence that sub-arctic caribou do not exhibit fecundity until >3 years of age (Bergerud et al. 2010). As such, an enhanced statistical model that accounts for female caribou fecundity at >3 years of age would provide a more accurate representation of reproductive success in the EMCC caribou herd. Similarly, improving the specificity of sex and age classifications, including yearlings and pre-parturient females, would allow for analysis of recruitment rates and more robust estimates of reproductive success. Direct comparison of age composition findings with findings from aerial surveys would provide more evidence to analyze the efficacy of trail cameras in estimating age ratios in migratory ungulates. Further, a long-term trail camera study within a greater geographical zone that includes analysis of calf: adult and calf: cow ratios within the caribou winter range would allow for greater confidence in estimates of reproductive success and overall recruitment within the Cape Churchill caribou herd. Lastly, incorporation of predator occurrences within the caribou summer range and analysis of other potential causes of calf mortality such as extreme weather events, disease, and maternal health, would allow for a better understanding of factors influencing calf survival in the Cape Churchill caribou herd. Together, these approaches could inform standardized frameworks in interpreting temporal variation in age ratios and strengthen the overall use of minimally invasive wildlife monitoring tools in caribou conservation research.

## Conclusion

Our study found that calf: adult and estimated calf: cow ratios followed similar seasonal patterns across both study years, although 2023 displayed an overall greater number of calves per 100 adults or cows. Peak ratios were observed later than hypothesized, with an unexpected, temporary decline occurring during mid-summer. Overall, estimated mean calf: cow ratios in the Eastern Migratory Cape Churchill caribou herd across both study years varied over nine weeks post-calving, from the first week of June to the last week of July, ranging from 27.7 to 42.1 calves per 100 cows. A subsequent calf: cow ratio of 23.7 calves per 100 cows in the first week of August underscores a critical challenge of this study – distinguishing between altered spatial distribution related to seasonal migration patterns and true changes in herd composition. These findings will inform future trail camera studies focused on refining population estimates for migratory ungulates, ultimately contributing to more effective and minimally invasive monitoring techniques. This approach shows promise for monitoring seasonal age ratio patterns using trail cameras, while comparison with aerial surveys or other population monitoring methods remains necessary. Future research of the Cape Churchill caribou herd should prioritize distinguishing whether the observed decline in age ratios reflects calf mortality, migration or detection bias. Continued research on migratory caribou is essential to improve our understanding of the factors influencing calf recruitment and survival, thereby informing targeted management strategies to support long-term caribou population stability.

## Acknowledgements

This study was funded by the University of Saskatchewan, Wapusk National Park, the National Sciences and Engineering Research Council of Canada, and the Canada Polar Continental Shelf Program and considerable logistical support was provided by the Churchill Northern Studies Centre, Manitoba Natural Resources and Indigenous Futures, and Prairie and Hudson Bay Helicopters. D. Leask contributed significantly to study design. M. Gillespie provided ongoing insights into our understanding the caribou and the study area, helping to inform our hypotheses. This has been a collaborative effort with the University of Saskatchewan, Parks Canada, and the Manitoba Métis Federation and we thank C. Lochansky, L. Fishback, E. Roberts, R. Bartel, C. Staub, J. Rogers and the International Student-Led Arctic Monitoring and Research team. Many thanks to all University of Saskatchewan, Parks Canada and Manitoba Métis Federation field crew members and field students who have contributed to the inception of this project since 2021.

## Author Contribution Statement

For this study KL, JC, RT, and RKB, all equally contributed to study conceptualization, data curation, and formal analysis. RKB and RT did the funding acquisition, RKB, RT, and JC did the supervision and project administration. KL wrote the original draft and JC, RT, DC, KH, PC, and RB all contributed significantly to reviewing and editing multiple revisions.

## Data Availability

The trail camera photos are co-owned by the University of Saskatchewan and Parks Canada under a data sharing agreement and may be requested through both parties.

## Community Involvement Statement

This research is based on over 20 years of collaboration with people living around Wapusk National Park, especially the community of Churchill, Manitoba and drinking many cups of tea talking about wildlife and habitats in the area. We hope that this work is useful to the people living in the region and resource managers responsible for a sustainable caribou population. We thank the late Dene Elder Caroline Bjorklund, who taught us to respect the land and the animals and whose teaching informs all our work. Geoff Bussidor kindly spent time with us on the land in the caribou calving range and taught us to give tobacco back to the land as thanks for the information we collect. We thank the many people that shared their knowledge and experience.

